# Seminolipids in germ cells contribute to intercellular bridge organization and blood–testis barrier integrity

**DOI:** 10.64898/2026.11.30.770112

**Authors:** Kanon Akiyama, Airi Nakano, Tokuko Iwamori, Haruhiko Adachi, Shunsuke Suzuki, Hideo Matsumura, Yohei Minakuchi, Atsushi Toyoda, Tatsuyuki Yamashita, Koichi Honke, Yoshitaka Fujihara, Seiji Takashima

**Affiliations:** Department of Science and Technology, Graduate School of Medicine, Science and Technology, Shinshu University, Ueda 386–8567, Japan; Department of Textile Science and Technology, Interdisciplinary Graduate School of Science and Technology, Shinshu University, Ueda 386–8567, Japan; Laboratory of Zoology, Graduate School of Agriculture, Kyushu University, Fukuoka, Japan; Department of Applied Biology, Faculty of Textile Science and Technology, Shinshu University, Ueda 386–8567, Japan; Department of Agricultural and Life Sciences, Faculty of Agriculture, Shinshu University, Nagano 399–4598, Japan; Gene Research Centre, Shinshu University, Ueda 386–8567, Japan; Comparative Genomics Laboratory, National Institute of Genetics, Mishima 411–8540, Japan; Advanced Genomics Center, National Institute of Genetics, Mishima 411–8540, Japan; Department of Biochemistry, Kochi University Medical School, Nankoku, Kochi, Japan; Center for Innovative and Translational Medicine, Kochi University Medical School, Nankoku, Kochi, Japan; Department of Advanced Medical Technologies, National Cerebral and Cardiovascular Center, Suita 564–8565, Japan; Research Institute for Microbial Diseases, Osaka University, Suita 565– 0871, Japan; Center for Drug Discovery, Baylor College of Medicine, Houston, TX 77030, USA; Department of Pathology & Immunology, Baylor College of Medicine, Houston, TX 77030, USA; Department of Biotechnology, Institute for Biomedical Sciences, Interdisciplinary Cluster for Cutting Edge Research, Shinshu University, Matsumoto 390–8621, Japan; Shinshu Sustainability Transformation Institute, Shinshu University, Matsumoto 390–8621, Japan

**Author notes:** These authors contributed equally to this work (Kanon Akiyama, Airi Nakano). Research Fellow of the Japan Society for the Promotion of Science, Tokyo, Japan, and Department of Nutritional Sciences, Nakamura Gakuen University, Fukuoka 814–0198, Japan (Tokuko Iwamori). Institute for Advanced Biosciences, Keio University, Tsuruoka, Yamagata 997–0017, Japan (Haruhiko Adachi).

**Keywords:** Seminolipid, Spermatogenesis, Blood–testis barrier, Intercellular bridge

## Abstract

Seminolipid is a testis-enriched sulfated glycolipid whose biosynthesis depends on UDP-galactose:ceramide galactosyltransferase (UGT8A). How seminolipid contributes to germ cell organization and blood–testis barrier (BTB) integrity remains unclear. Here, we identified a *Th-EGFP* transgene insertion that disrupts the *Ugt8a* locus. Homozygous mice exhibited spermatogenic arrest and multinucleated giant cell (MGC) formation. Seminolipid was detected on spermatocyte membranes from leptotene through pachytene in control testes and was undetectable on spermatocyte membranes in mutant testes. Elongated TEX14-positive structures were detected in early pachytene spermatocytes and within MGCs, and tracer assays revealed increased BTB permeability. Transplantation of *Ugt8a*-mutant spermatogonial stem cells (SSC) into wild-type recipient testes reproduced MGC formation, abnormal TEX14 morphology, and increased BTB permeability. Together, these findings support a role for UGT8A-dependent lipids in germ cells, including seminolipid, in maintaining intercellular bridge organization and BTB integrity during spermatogenesis.

## INTRODUCTION

During mammalian spermatogenesis, developing germ cells remain connected by intercellular bridges, forming syncytia that allow the exchange of cytoplasmic contents and support coordinated development (Huckins and Oakberg, 1978; Greenbaum et al., 2011). TEX14 is a core structural component of these bridges (Greenbaum et al., 2006; Iwamori et al., 2010; 2011). In *Tex14*-deficient mice, germ cell intercellular bridges fail to form and spermatogenesis arrests at the spermatocyte stage (Greenbaum et al., 2006). Recent work has also shown that loss of intercellular bridges disrupts the coordination of meiotic entry (Sorkin et al., 2025). As spermatocytes develop, they also cross the blood–testis barrier (BTB), which is formed by junctions between adjacent Sertoli cells. The barrier must accommodate spermatocyte passage while maintaining separation between the basal and adluminal compartments. How germ cell membrane composition contributes to the organization of intercellular bridges and BTB integrity remains poorly understood.

Seminolipid is a testis-enriched sulfated glyceroglycolipid (Ishizuka, 1997; Honke, 2013). Its biosynthesis involves galactosylation by ceramide galactosyltransferase (UGT8A), followed by sulfation by cerebroside sulfotransferase (GAL3ST1) (Honke, 2013). Studies on ether lipid-deficient mice have linked altered lipid composition to defective BTB remodeling and increased barrier permeability (Komljenovic et al., 2009). Whether disruption of the seminolipid biosynthetic pathway alters intercellular bridge architecture or compromises BTB integrity is unclear.

Here, we identified a *Th-EGFP* transgene insertion that disrupts *Ugt8a* and used this mouse line to examine the consequences of the mutation during spermatogenesis. Loss of detectable seminolipid from spermatocyte membranes was accompanied by multinucleated giant cell formation, abnormal TEX14-positive bridge morphology detectable in early pachytene spermatocytes, and increased BTB permeability. These phenotypes were reproduced in recipient testes following transplantation of spermatogonial stem cells (SSCs) carrying the disrupted *Ugt8a* allele. Together, these findings support a role for UGT8A-dependent lipids in germ cells, including seminolipid, in maintaining intercellular bridge organization and BTB integrity.

## RESULTS

### The *Th-EGFP* transgene insertion disrupts the *Ugt8a* locus

The *Th-EGFP* 21-31 line was developed to label dopaminergic neurons with EGFP (Matsushita et al., 2002). To identify the transgene integration site and reconstruct the inserted sequence, we performed long-read sequencing. The insertion replaced an approximately 29.8-kb segment of the *Ugt8a* locus, including exon 2, which contains the translation initiation codon (Fig. 1A). The reconstructed insertion contained an array of ten copies of the *Th* promoter–EGFP–pA cassette and two mouse genomic fragments of 28.8 kb and 26.9 kb derived from chromosomes 2 and 4, respectively (Fig. 1B). A detailed map of the insertions is shown in Fig. S1. We refer to mice homozygous for the disrupted allele as *Ugt8a*^*Tg/Tg*^. In this colony, *Ugt8a*^*Tg/Tg*^ mice grew more slowly than wild-type littermates after approximately three weeks of age and had lower body weights in adulthood (Fig. S2A–C). All *Ugt8a*^*Tg/Tg*^ mice in the survival cohort died within 20 weeks of birth, whereas all wild-type controls survived throughout the 20-week observation period (Fig. S2D). The mutant mice exhibited tremors (Supplementary Video 1) and hindlimb clasping during tail suspension (Fig. S2E). In the open-field test, they reached lower peak speeds and traveled shorter distances than wild-type mice (Fig. S2F,G). RT–PCR analysis showed prominent *Ugt8a* signals in the brain and kidney. *Ugt8a* transcripts were also detected in the testis (Fig. 1C).

**Fig. 1.**
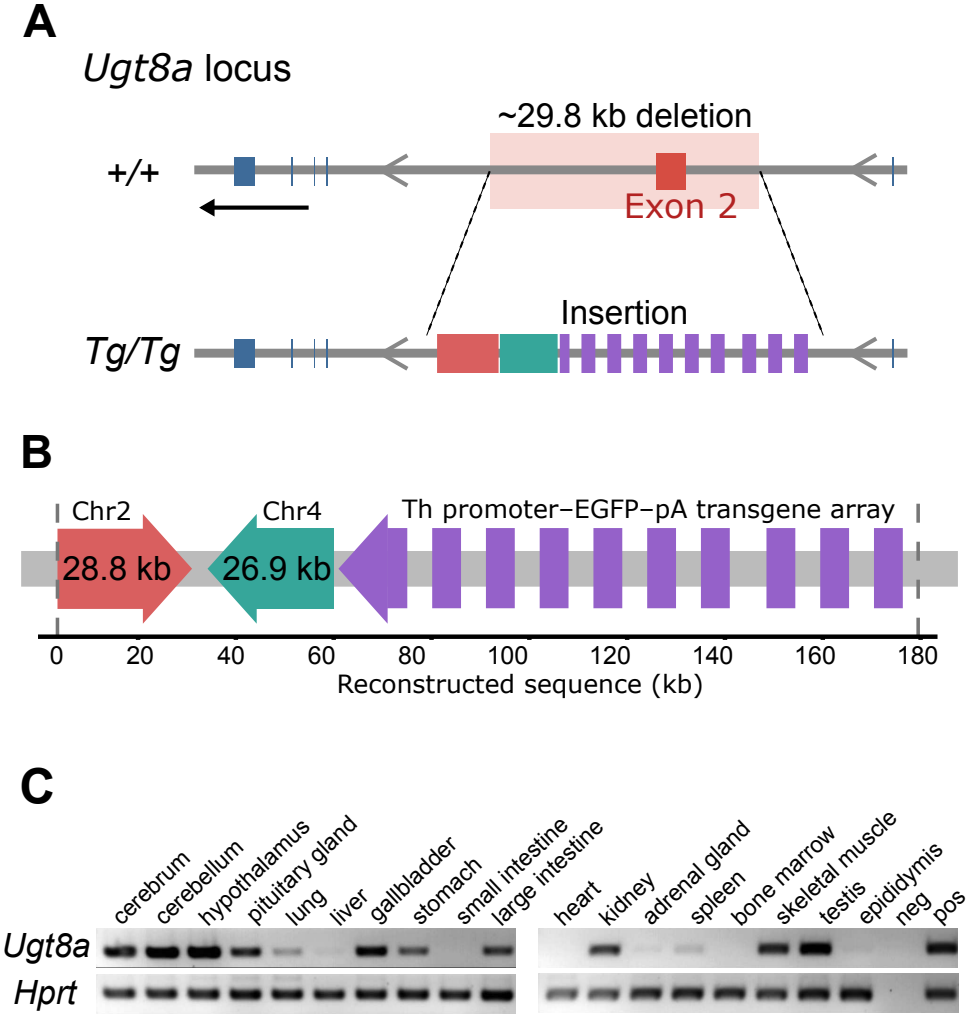
Genomic structure of the *Ugt8a* locus in *Th-EGFP* transgenic mice. (A) Schematic of the *Ugt8a* locus in wild-type (+/+) and homozygous transgenic (Tg/Tg) mice. Long-read sequencing showed that the insertion replaced approximately 29.8 kb of genomic sequence, including exon 2, which contains the translation initiation codon. (B) Structure of the reconstructed insertion, comprising a 28.8-kb fragment derived from chromosome 2, a 26.9-kb fragment derived from chromosome 4, and an array of ten copies of the *Th* promoter–EGFP–pA cassette. (C) RT-PCR analysis of *Ugt8a* expression in the indicated mouse organs and tissues.

### Spermatogenic defects and multinucleated giant cell formation in *Ugt8a*^*Tg/Tg*^ mice

To characterize the testicular phenotype, we first compared the testis size and weight between *Ugt8a*^*+/+*^ and *Ugt8a*^*Tg/Tg*^ mice. The testes of *Ugt8a*^*Tg/Tg*^ mice were visibly smaller than those of *Ugt8a*^*+/+*^ mice (Fig. 2A). Both the left testis weight and the ratio of left testis weight to body weight were reduced in *Ugt8a*^*Tg/Tg*^ mice. This ratio was approximately half that of *Ugt8a*^*+/+*^ mice (Fig. 2B). Histological analysis of H&E-stained testis sections revealed spermatogenic arrest at the spermatocyte stage and frequent formation of MGCs in *Ugt8a*^*Tg/Tg*^ mice (Fig. 2C). Both the percentage of seminiferous tubules containing MGCs and the number of MGCs per tubule were significantly higher in *Ugt8a*^*Tg/Tg*^ mice than in *Ugt8a*^*+/+*^ mice (Fig. 2D). To assess whether MGC formation also occurred in mice carrying an independent *Ugt8a* allele, we generated a CRISPR–Cas9-mediated exon 2 deletion allele (Fig. S3A). We refer to mice heterozygous for this deletion as *Ugt8a*^Δ*ex2/+*^ mice. Only one *Ugt8a*^Δ*ex2/+*^ mouse survived phenotypic analysis. Similar to *Ugt8a*^*Tg/Tg*^ mice, this heterozygous mouse exhibited tremors (Supplementary Video 2). The body weight and left testis weight are shown alongside those of the other genotypes (Fig. S3B).

**Fig. 2.**
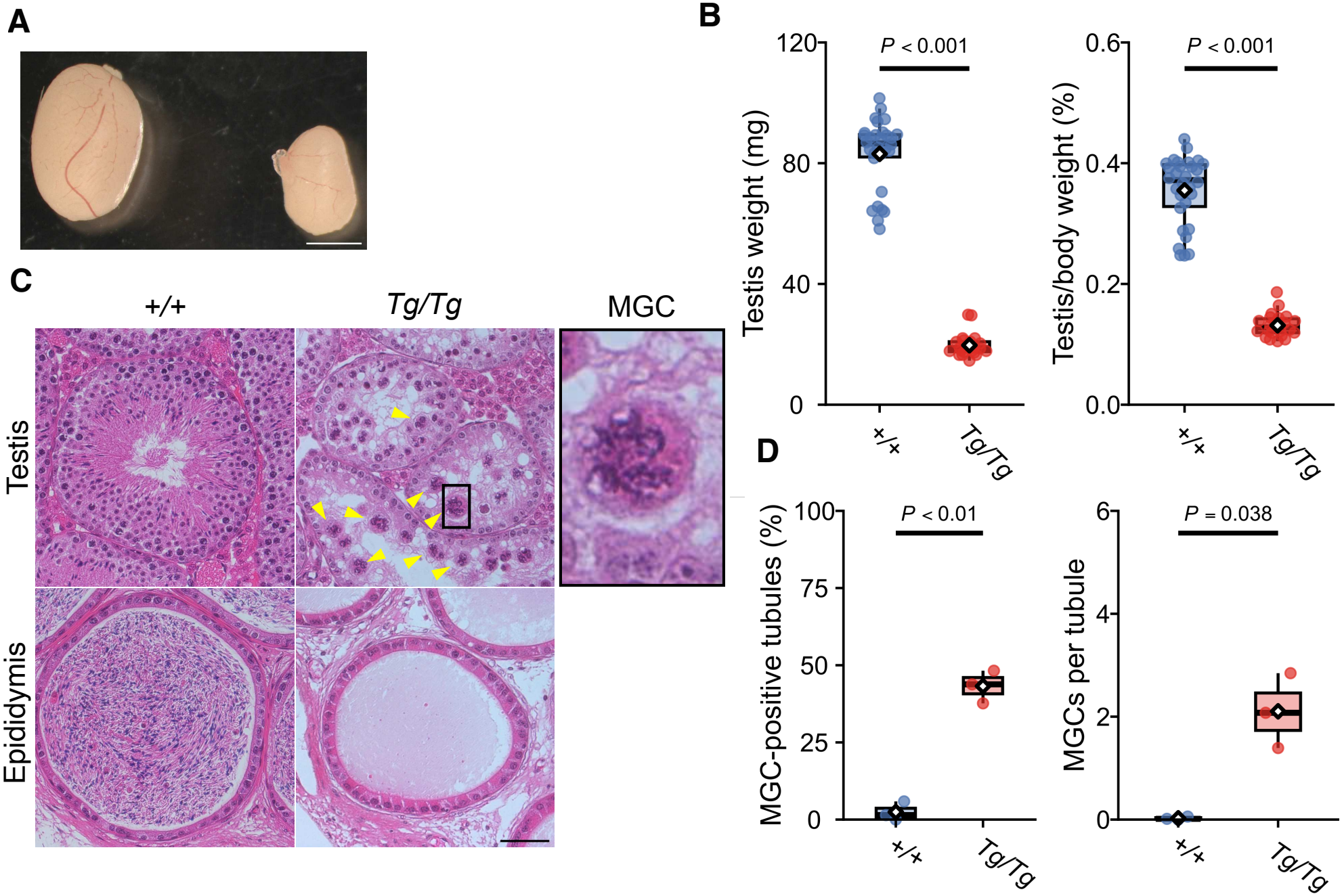
Spermatogenic defects and multinucleated giant cell formation in *Ugt8a*^*Tg/Tg*^ mice. (A) Representative images of testes from wild-type (+/+) and homozygous transgenic (Tg/Tg) mice. (B) Left testis weight (left) and the ratio of left testis weight to body weight (right) in *Ugt8a*^*+/+*^ (*n* = 30), *Ugt8a*^*Tg/Tg*^ (*n* = 22) mice. (C) Representative H&E-stained testis sections from *Ugt8a*^*+/+*^ and *Ugt8a*^*Tg/Tg*^ mice. Yellow arrowheads indicate multinucleated giant cells (MGCs). (D) Percentage of seminiferous tubules containing MGCs and number of MGCs per seminiferous tubule in *Ugt8a*^*+/+*^ and *Ugt8a*^*Tg/Tg*^ mice (*n* = 3 mice per genotype). Statistical significance was assessed using two-tailed Welch’s *t*-test unless otherwise indicated. Scale bars: (A), 2 mm and (C), 50 µm.

### Seminolipid is undetectable on spermatocyte membranes in *Ugt8a*^*Tg/Tg*^ testes

Having observed spermatogenic defects in *Ugt8a*^*Tg/Tg*^ mice, we examined seminolipid biosynthesis and localization. We used RT–qPCR to compare the testicular expression of genes in the seminolipid biosynthetic pathway between *Ugt8a*^*+/+*^ and *Ugt8a*^*Tg/Tg*^ mice (Fig. 3A,B). In *Ugt8a*^*Tg/Tg*^ testes, *Ugt8a* transcripts were barely detectable. Expression of *Gnpat* and *Far1* was significantly reduced, whereas *Gal3st1* expression was significantly increased (Fig. 3B). To visualize seminolipid, we performed immunofluorescence staining with the mouse monoclonal antibody DI8, which recognizes the terminal 3-O-sulfated galactose moiety (Fig. 3A) (Cheng et al., 2005). In *Ugt8a*^*+/+*^ testes, strong DI8 immunoreactivity outlined spermatocyte plasma membranes. Additional fluorescence around the basement membrane and in the interstitium persisted when DI8 was omitted, consistent with the detection of endogenous mouse immunoglobulins by the anti-mouse secondary antibody (Fig. 3C and Fig. S4). To reduce this background, we also examined SCID testes, in which basement membrane and interstitial fluorescence was undetectable and DI8 labeling of spermatocyte plasma membranes remained clear (Fig. 3C). In *Ugt8a*^*Tg/Tg*^ testes, DI8 labeling of spermatocyte plasma membranes was undetectable (Fig. 3C). Luminal fluorescence persisted in some *Ugt8a*^*Tg/Tg*^ seminiferous tubules when DI8 was omitted. Under the same conditions, luminal fluorescence was undetectable in *Ugt8a*^*+/+*^ tubules (Fig. S4). To determine when seminolipid was detectable during spermatocyte development, we assigned stages of the seminiferous epithelial cycle in SCID testes using STRA8 and PNA staining patterns. Membrane-associated DI8 immunoreactivity was detectable from stage VIII leptotene spermatocytes through stage VIII pachytene spermatocytes (Fig. 3D).

**Fig. 3.**
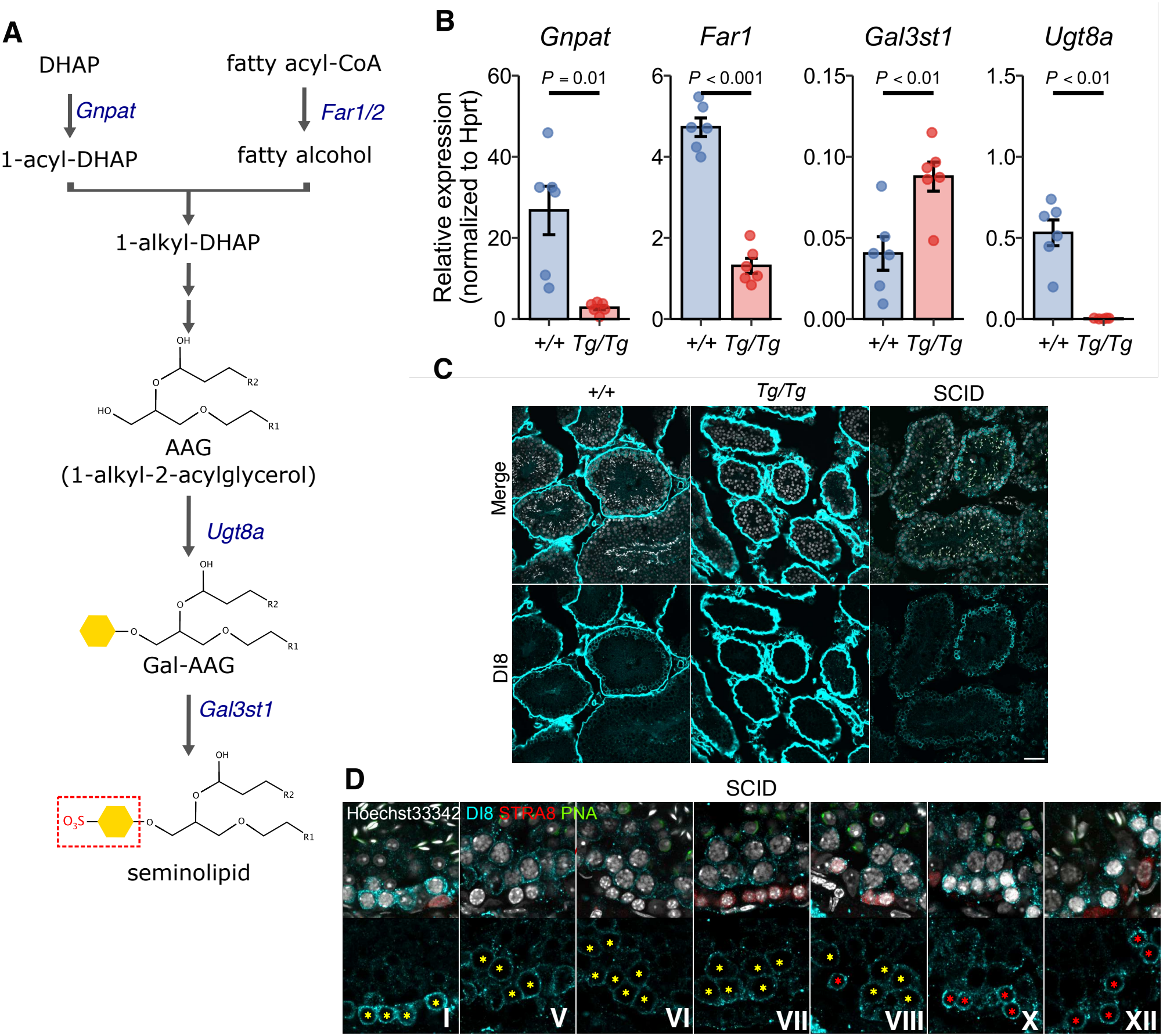
Seminolipid was detected from stage VIII leptotene spermatocytes to stage VIII pachytene spermatocytes. (A) Schematic overview of seminolipid biosynthesis. The red box indicates the epitope recognized by the DI8 monoclonal antibody. (B) Relative expression levels of genes encoding enzymes involved in seminolipid biosynthesis in *Ugt8a*^*+/+*^ (*n* = 6) and *Ugt8a*^*Tg/Tg*^ (*n* = 6) testes, as determined by RT-qPCR. Expression levels were normalized to *Hprt*. (C) Immunofluorescence staining of seminolipid in *Ugt8a*^*+/+*^, *Ugt8a*^*Tg/Tg*^ , and SCID mouse testes using the DI8 monoclonal antibody. Yellow and red arrowheads indicate leptotene and pachytene spermatocytes, respectively. (D) Representative images showing seminolipid localization across the seminiferous epithelial cycle in SCID mice. Seminolipid was detected with the DI8 antibody, and stages were assigned based on STRA8 and PNA staining patterns. Yellow asterisks indicate pachytene spermatocytes, and red asterisks indicate leptotene and zygotene spermatocytes. Statistical significance was assessed using two-tailed Welch’s *t*-test. Scale bars: (C), 50 µm.

### Intercellular bridge abnormalities emerge in early pachytene spermatocytes

Given the frequent formation of MGCs in *Ugt8a*^*Tg/Tg*^ testes (Fig. 2D), we examined the organization of germ cell intercellular bridges using TEX14, a core structural component of these bridges. RT–qPCR analysis revealed that *Tex14* transcript levels were reduced in *Ugt8a*^*Tg/Tg*^ testes compared with those in *Ugt8a*^*+/+*^ testes (Fig. 4A). TEX14 protein was readily detected by immunofluorescence, allowing for the assessment of its localization and structural organization. In *Ugt8a*^*+/+*^ testes, TEX14 exhibited characteristic ring-shaped localization at intercellular bridges (hereafter referred to as TEX14 rings). In *Ugt8a*^*Tg/Tg*^ testes, TEX14 rings in zygotene spermatocytes were comparable to those in *Ugt8a*^*+/+*^ testes. However, elongated, line-like TEX14 patterns were frequently observed in early pachytene spermatocytes. Similar abnormalities were observed in MGCs (Fig. 4B).

**Fig. 4.**
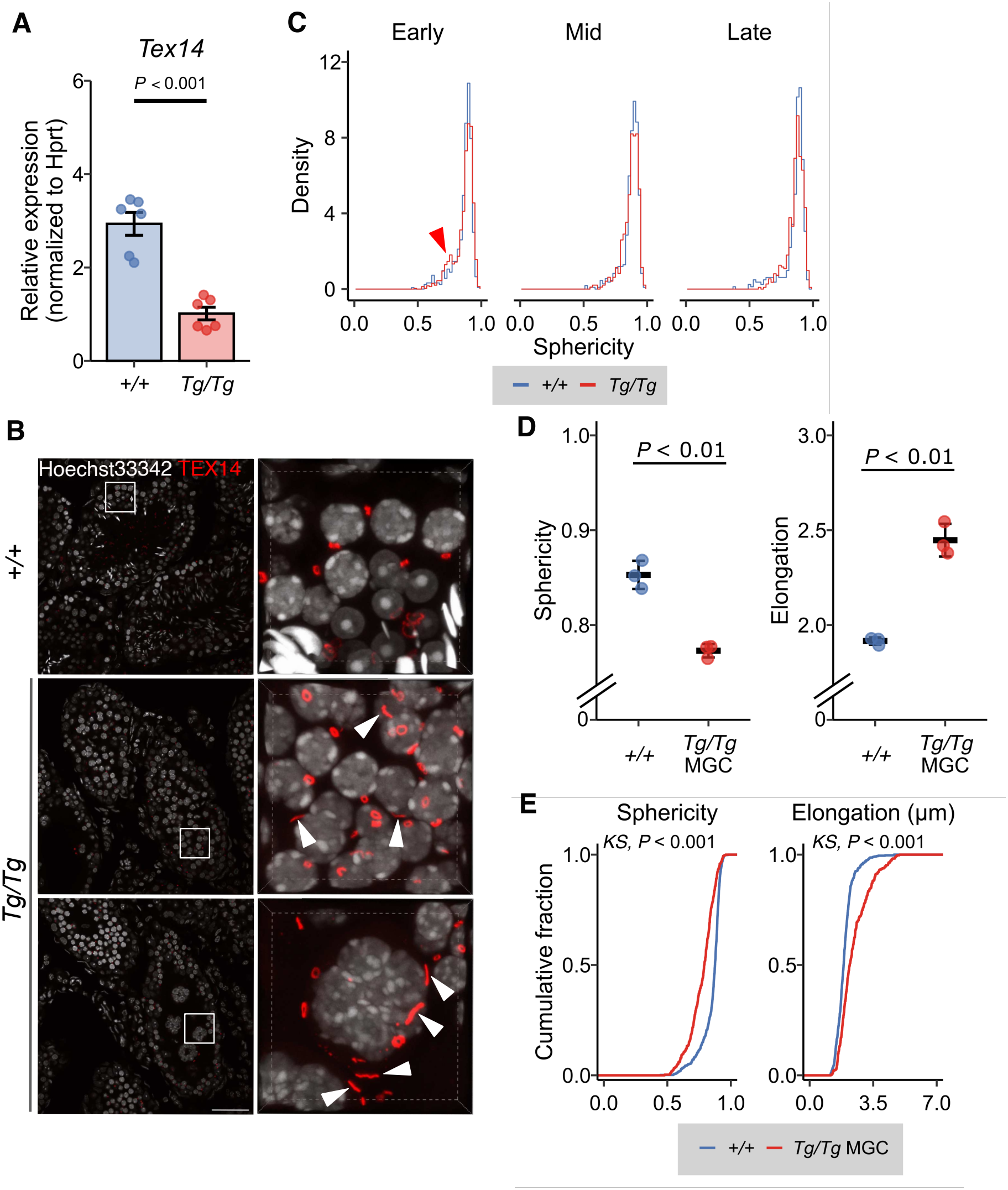
Altered TEX14 organization in *Ugt8a*^*Tg/Tg*^ spermatocytes. (A) Relative *Tex14* expression normalized to *Hprt*. (B) Representative TEX14 immunofluorescence images and 3D renderings. White arrowheads indicate elongated TEX14-positive structures. (C) Density histograms of TEX14 sphericity across early (I–V), middle (VI–IX), and late (X–XII) seminiferous epithelial stages. Red arrowheads indicate secondary peaks identified by the ACR mode test. (D) Sphericity and elongation of TEX14-positive structures in early stage *Ugt8a*^*+/+*^ spermatocytes and MGC-associated structures in *Ugt8a*^*Tg/Tg*^ mice. Each dot represents one structure. Mouse-level morphological analyses are provided in Supplementary Tables S1 and S2. (E) Empirical cumulative distribution functions (ECDFs) of the measurements in (D). Data in (A) and (D) are mean *±* SE. Statistical analyses used Welch’s *t*-test, and the Kolmogorov–Smirnov test (E). Statistical significance was assessed using two-tailed Welch’s *t*-test. Scale bar: (B), 50 µm. The 3D regions in (B) measure 35.41 µm *×* 35.41 µm (XY).

To quantify these morphological abnormalities, we grouped the stages of the seminiferous epithelial cycle into early (I–V), middle (VI–IX), and late (X–XII) phases and analyzed the sphericity distributions of TEX14-positive structures in spermatocyte-containing regions. In *Ugt8a*^*+/+*^ testes, the distributions were consistently centered around 0.9 across all phases. In *Ugt8a*^*Tg/Tg*^ testes, the early-phase distribution exhibited a minor peak at approximately 0.7, in addition to the major peak near 0.9 (Fig. 4C). Of the distributions tested, the ACR test rejected the null hypothesis of unimodality only for the early-phase distribution in *Ugt8a*^*Tg/Tg*^ testes (P = 0.029), supporting the presence of an additional low-sphericity population.

To investigate whether low sphericity was associated with MGC formation, we selectively analyzed TEX14-positive structures within MGCs. MGC-associated TEX14 structures had a mean sphericity of approximately 0.77 and exhibited significantly lower sphericity than TEX14 rings in spermatocyte-containing regions of early-phase *Ugt8a*^*+/+*^ seminiferous tubules (Fig. 4D–E). This difference was consistent across individual mice, with mean sphericity values of 0.839–0.868 in *Ugt8a*^*+/+*^ mice and 0.765– 0.777 in *Ugt8a*^*Tg/Tg*^ mice (Supplementary Table S1). Additional morphometric analyses revealed greater elongation and a longer major axis in MGC-associated TEX14 structures, with no significant differences in minor-axis length or equivalent diameter (Supplementary Table S2). Together, these findings indicate that abnormal TEX14 morphology is detectable in early pachytene spermatocytes and that MGC-associated TEX14 structures are less spherical and more elongated.

### BTB integrity is impaired in *Ugt8a*^*Tg/Tg*^ mice

The luminal fluorescence observed in no-primary-antibody controls for *Ugt8a*^*Tg/Tg*^ testes (Fig. S4) prompted us to test whether the BTB was compromised in these mice. We assessed BTB permeability using an NHS–biotin tracer, which was visualized with fluorescent avidin. Tracer penetration into the adluminal compartment was more frequently observed in *Ugt8a*^*Tg/Tg*^ testes than in *Ugt8a*^*+/+*^ testes (Fig. 5A). Quantification showed that the percentage of tracer-permeable seminiferous tubules was significantly higher in *Ugt8a*^*Tg/Tg*^ testes than in *Ugt8a*^*+/+*^ controls (Fig. 5B), indicating impaired BTB barrier function.

**Fig. 5.**
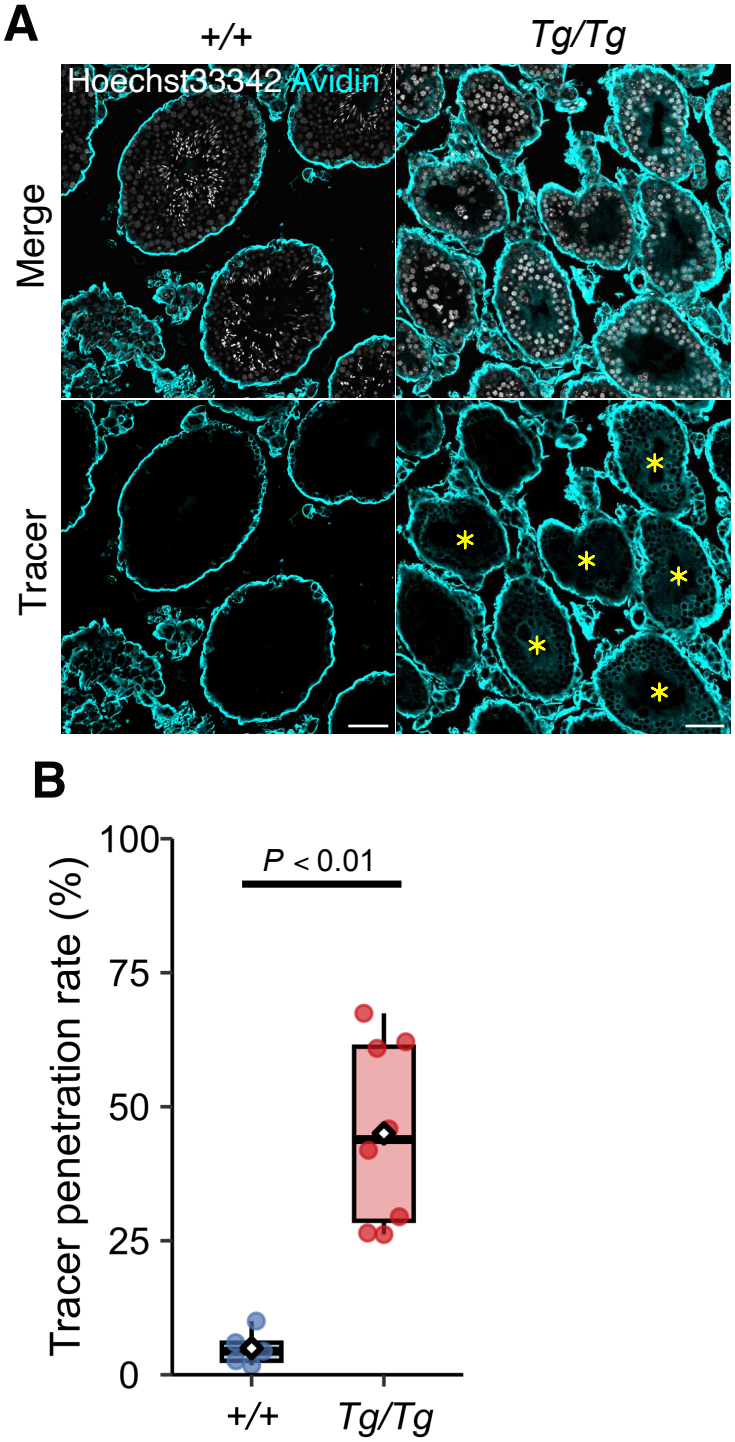
Impaired BTB in *Ugt8a*^*Tg/Tg*^ mice. (A) Representative images of the BTB tracer assay using NHS-biotin, visualized with avidin. Asterisks indicate tracer-permeable seminiferous tubules. (B) Quantification of the percentage of seminiferous tubules showing tracer penetration in *Ugt8a*^*+/+*^ (*n* = 5) and *Ugt8a*^*Tg/Tg*^ (*n* = 8) testes. Statistical significance was assessed using a two–tailed Welch’s *t*-test. Scale bar: (A), 50 µm.

### Testicular defects in *Ugt8a*^*Tg/Tg*^ mice are driven by mutant germ cells

Next, we asked whether germ cells from *Ugt8a*^*Tg/Tg*^ mice could reproduce MGC formation, altered TEX14 morphology, and BTB dysfunction in recipient testes. To address this question, we performed SSC transplantation using EGFP-labeled *Ugt8a*^*+/+*^ and *Ugt8a*^*Tg/Tg*^ donor cells (Ogawa et al., 1997). Donor-derived colonies were analyzed three months after transplantation (Fig. 6A). Recipient testes repopulated with *Ugt8a*^*+/+*^ donor cells exhibited complete spermatogenesis with normal TEX14 rings (Fig. 6B,C). In contrast, recipient testes repopulated with *Ugt8a*^*Tg/Tg*^ donor cells developed MGCs accompanied by elongated TEX14-positive structures, reproducing the abnormalities observed in intact *Ugt8a*^*Tg/Tg*^ testes (Fig. 6C). To determine whether BTB dysfunction was also reproduced after transplantation, we performed tracer assays in recipient testes. Seminiferous tubules repopulated with *Ugt8a*^*+/+*^ donor cells largely excluded the tracer from the adluminal compartment, whereas tracer penetration was observed in numerous tubules repopulated with *Ugt8a*^*Tg/Tg*^ donor cells (Fig. 6D). Together, these findings indicate that mutant germ cells drive MGC formation, abnormal TEX14 morphology, and increased BTB permeability in recipient testes.

**Fig. 6.**
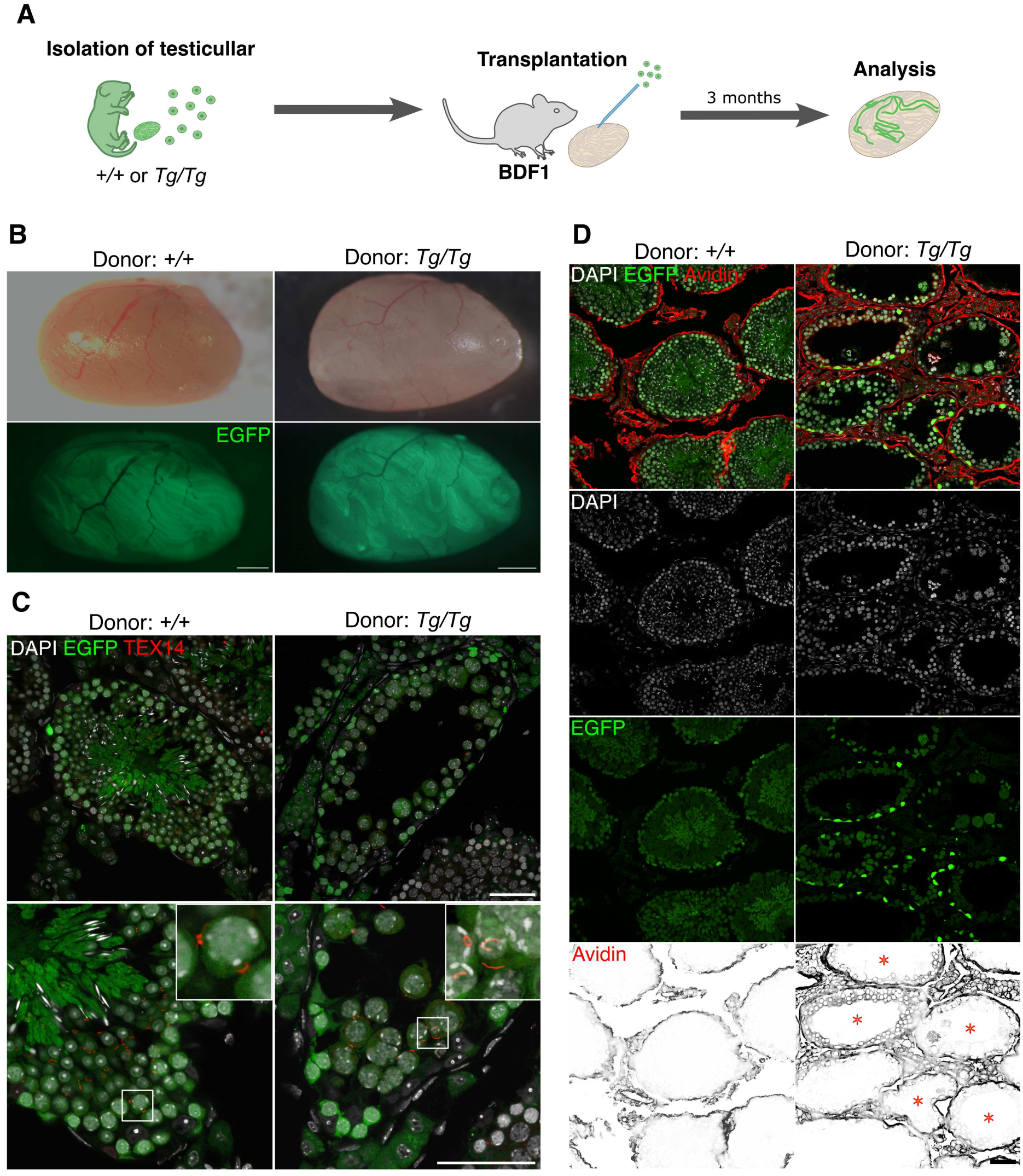
Germ cell–autonomous induction of multinucleated giant cells by seminolipid deficiency. (A) Experimental scheme of SSC transplantation. (B) Representative gross appearance of recipient testes under bright-field (left) and EGFP fluorescence (right). (C) Immunofluorescence staining of TEX14 in GFP-positive donor-derived germ cell colonies in recipient testes. (D) Representative images of the BTB tracer assay in GFP-positive donor-derived germ cell colonies in recipient testes. Asterisks indicate tracer-permeable seminiferous tubules. Scale bars: (B), 1 cm; (C), (D), 50 µm.

## DISCUSSION

In this study, we demonstrated that UGT8A-dependent lipid biosynthesis contributes to germ cell organization and maintenance of BTB function. In mice carrying a disrupted *Ugt8a* allele, loss of seminolipid (Fig. 3C) was accompanied by MGC formation (Fig. 2C, D), altered morphology of TEX14-positive intercellular bridges (Fig. 4), and impaired BTB integrity (Fig. 5). These abnormalities were reproduced following transplantation of *Ugt8a*-mutant germ cells into wild-type recipient testes. Previous studies using UGT8A- and CST-deficient mice established that seminolipid is essential for normal spermatogenesis and that its deficiency causes MGC formation (Fujimoto et al., 2000; Zhang et al., 2005). In *Stx2*-mutant mice, multinucleated spermatocyte formation was accompanied by altered sulfoglycolipid localization, suggesting a role for STX2 in seminolipid trafficking during meiotic prophase (Fujiwara et al., 2013). In addition, ether lipid deficiency has been reported to compromise BTB function (Komljenovic et al., 2009). However, the contribution of germ cell lipid biosynthesis to these abnormalities and the maintenance of seminiferous epithelial integrity remain incompletely understood. Our findings demonstrate that UGT8A deficiency in germ cells can induce both germ cell structural abnormalities and BTB dysfunction in a wild-type testicular environment (Fig. 6C,D), highlighting a germ cell-dependent contribution to the maintenance of seminiferous epithelial integrity.

MGC formation is a prominent feature of spermatogenic defects in *Ugt8a*-mutant mice(Fujimoto et al., 2000). To investigate the developmental stage at which this abnormality emerges and its relationship to intercellular bridge organization, we examined the localization and morphology of TEX14, an essential component of germ cell intercellular bridges. Previous studies have demonstrated that *Tex14*-deficient mice fail to form intercellular bridges and exhibit impaired meiotic progression (Greenbaum et al., 2006; 2007; 2011). In contrast, TEX14-positive structures remained detectable in *Ugt8a*-mutant spermatocytes, including within MGCs. Whereas TEX14 retained a characteristic ring-shaped organization in zygotene spermatocytes, elongated, line-like TEX14-positive structures became apparent in early pachytene spermatocytes (Fig. 4B). Three-dimensional morphometric analysis showed that TEX14-positive structures within MGCs in *Ugt8a*^*Tg/Tg*^ testes had significantly lower sphericity than those in early pachytene spermatocytes in *Ugt8a*^*+/+*^ testes (Fig. 4D, E). MGC-associated structures also exhibited increased elongation, with no detectable difference in equivalent diameter between the two groups (Supplementary Table S2). These observations suggest that MGC formation and alterations in intercellular bridge-associated structures emerge around the early pachytene stage. Notably, TEX14-positive structures were retained within MGCs despite their altered morphology, indicating that the abnormality involves a change in structural organization rather than a complete loss of TEX14 localization. Although MGC formation appeared to precede the elongation of TEX14-positive structures in our morphological observations, the temporal relationship between these events could not be established definitively. Thus, it remains unclear whether alterations in intercellular bridge organization contribute to MGC formation or arise as a consequence of it.

Another important finding of this study was the impairment of BTB function associated with UGT8A deficiency. The BTB is formed primarily by junctional complexes between adjacent Sertoli cells and maintains a specialized microenvironment surrounding developing germ cells (Cheng and Mruk, 2012). Germ cells can actively participate in their own passage across this barrier, as shown by the role of RAC1-dependent claudin expression in transplanted spermatogonial stem cells during their migration from the tubular lumen to the basal niche (Takashima et al., 2011). An association between membrane lipids and BTB function has previously been reported in *Gnpat*-deficient mice, in which impaired ether lipid biosynthesis was accompanied by abnormal expression and localization of the BTB-associated protein claudin-3 and increased tracer permeability (Komljenovic et al., 2009). In the present study, *Ugt8a*-mutant testes exhibited significantly increased tracer penetration into the adluminal compartment of seminiferous tubules, demonstrating impaired BTB barrier function (Fig. 5). Because seminolipid biosynthesis requires both an ether lipid precursor and UGT8A-mediated galactosylation, the loss of seminolipids is common to both models. The increased BTB permeability observed in both models suggests that seminolipids may contribute to barrier integrity. The tracer assay establishes a functional barrier defect; however, the molecular and structural basis of increased permeability remains unclear.

A particularly important finding of this study is that these abnormalities can be induced by UGT8A-deficient germ cells, as demonstrated by SSC transplantation. Previous work showed that transplantation of wild-type germ cells into testes lacking CST, an enzyme required for seminolipid biosynthesis, permitted donor-derived spermatogenesis (Zhang et al., 2005). This observation indicated that a host environment deficient in seminolipid biosynthesis can nevertheless support the development of normal germ cells. In the present study, we performed a reciprocal approach by transplanting *Ugt8a*-mutant germ cells into wild-type recipient testes. MGC formation and abnormal TEX14-positive structures were reproduced in donor-derived germ cells despite the presence of genetically normal Sertoli cells (Fig. 6C). Moreover, BTB dysfunction was also observed in recipient testes populated by mutant germ cells (Fig. 6D). These findings demonstrate that the observed abnormalities cannot be attributed solely to UGT8A deficiency in the host environment and can instead be induced by defects originating in germ cells. Notably, although the BTB is formed by Sertoli cells, its functional impairment was reproduced following the introduction of mutant germ cells, suggesting that the physiological state of germ cells contributes to the maintenance of BTB integrity. Thus, UGT8A-dependent lipid biosynthesis in germ cells appears to contribute not only to their own structural organization but also to the barrier function of the surrounding seminiferous epithelium.

Germ cell intercellular bridges and the BTB are distinct structures with different cellular components and physiological functions. Intercellular bridges connect adjacent germ cells and maintain cytoplasmic continuity, whereas the BTB is formed primarily by junctions between Sertoli cells and maintains a specialized microenvironment in the seminiferous epithelium. Our findings demonstrate that UGT8A deficiency in germ cells can alter intercellular bridge organization and impair BTB function. Seminolipid was detected along spermatocyte plasma membranes (Fig. 3C,D). Studies on glycosphingolipids have shown how glycolipids can participate in the lateral organization of the plasma membrane (Suzuki et al., 2023). These observations raise the possibility that the lipid composition of germ cell membranes, including seminolipids, contributes not only to the structural stability of germ cells but also to their functional interactions with the surrounding Sertoli cells. For example, alterations in germ cell membrane lipid composition could affect membrane biophysical properties or the localization of membrane-associated proteins, potentially influencing both intercellular bridge organization and interactions with Sertoli cells. However, because we did not directly examine membrane microorganization or membrane protein dynamics, these possibilities remain speculative. Furthermore, it remains unclear whether altered TEX14-positive structures and impaired BTB function arise through a shared lipid-dependent mechanism or independent pathways. Thus, our findings suggest that UGT8A-dependent lipid biosynthesis may support both germ cell structural organization and intercellular interactions, although the molecular mechanisms connecting these processes remain to be elucidated.

Several limitations should be considered when interpreting our findings. First, the genetic architecture of the *Ugt8a*-mutant mouse line used in this study is complex. In the *Th-EGFP* transgenic line, deletion of *Ugt8a* exon 2, which contains the translation initiation codon, was accompanied by the insertion of multiple transgene copies and genomic fragments derived from mouse chromosomes 2 and 4 (Fig. 1A,B). Therefore, potential contributions of the inserted sequences, in addition to the loss of UGT8A function, cannot be completely excluded. We also examined a mouse heterozygous for an independently generated CRISPR/Cas9-mediated deletion of *Ugt8a* exon 2 (Fig. S3A). This mouse exhibited tremors (Supplementary Video 2) and testicular MGC formation (Fig. S3C,D), supporting an association between these phenotypes and impaired UGT8A function. However, only one *Ugt8a*^Δ*ex2/+*^ mouse was available for analysis; therefore, we could not assess the reproducibility of these findings. MGCs were observed in this mouse but were absent in the *Ugt8a*^*Tg/+*^ mice examined (Fig. S3D). This discrepancy may reflect allele-specific effects, differences in genetic background, or other factors that remain unresolved. Accordingly, these genetic uncertainties should be taken into account when interpreting the relationship between genotype and phenotype in this study.

Second, *Ugt8a*-mutant mice exhibited severe systemic phenotypes. In addition to spermatogenic defects, these mice showed growth retardation (Fig. S2A–C), reduced survival (Fig. S2D), and motor abnormalities (Fig. S2E–G). UGT8A contributes to the biosynthesis of both seminolipids and galactosylceramide, the latter being an important component of myelin in the nervous system. The tremor observed in our mice (Supplementary Video 1) resembles that reported in *Ugt8a*-null mice and may reflect the loss of UGT8A-dependent myelin lipids, including galactosylceramide and sulfatide (Coetzee et al., 1996; Bosio et al., 1996). However, the possibility that compromised general health or impaired testicular development secondarily exacerbated spermatogenic defects or BTB dysfunction cannot be excluded. Following transplantation of mutant germ cells into wild-type recipient testes, MGC formation and abnormal TEX14-positive structures were observed (Fig. 6C), as well as BTB dysfunction (Fig. 6D). These findings argue against a purely systemic explanation for the testicular phenotypes. However, these transplantation experiments do not distinguish between secondary effects resulting from abnormal germ cell differentiation or degeneration and the direct effects of altered UGT8A-dependent lipid biosynthesis on Sertoli cell function.

Third, the phenotypes associated with loss of UGT8A function cannot be attributed exclusively to seminolipid deficiency. UGT8A participates in the biosynthesis of multiple glycolipid species (Honke, 2013), and although we confirmed the loss of seminolipid-associated immunoreactivity from spermatocyte membranes, we did not examine changes in other lipid species or the overall lipid composition of germ cell membranes. Furthermore, we did not directly determine the functional consequences of altered TEX14-positive morphology for intercellular bridges or identify the specific cellular interactions responsible for impaired BTB barrier function. Further investigation of lipid composition, membrane organization, and germ cell–Sertoli cell interactions will therefore be required to determine how seminolides and other UGT8A-dependent membrane lipids contribute to these phenotypes.

In conclusion, our findings demonstrate that UGT8A-dependent lipid biosynthesis contributes to the structural organization of germ cells and the maintenance of seminiferous epithelial barrier function. In particular, the reproduction of abnormal TEX14-positive structures, MGC formation, and BTB dysfunction following transplantation of UGT8A-deficient germ cells into wild-type recipient testes provide evidence for a germ cell-dependent contribution to the functional integrity of the seminiferous epithelium. These findings suggest that germ cell membrane lipids may support not only the structural organization of germ cells themselves but also their functional relationships with surrounding Sertoli cells, extending our understanding of membrane lipid function during spermatogenesis from individual germ cell development to the organization and maintenance of the seminiferous epithelium.

## MATERIALS AND METHODS

### Animals

Male C57BL/6NCrSlc, C.B-17/IcrHsd-*Prkdc*^scid^, and C57BL/6 Tg14(act-EGFP)OsbY01 (green) mice were purchased from Japan SLC (Shizuoka, Japan). B6.B6D2-Tg(*Th-EGFP*)21-31Koba mice, backcrossed into a C57BL/6J background, were obtained from the RIKEN BioResource Research Center (RBRC02095). All animals were maintained under a 12-h light/dark cycle with free access to food and water. The *Ugt8a* exon 2-deleted mouse line was generated by CRISPR–Cas9-mediated genome editing, as described previously (Fujihara et al., 2024). Genotyping and characterization of the transgene insertion site were performed by PCR using the oligonucleotides listed in Table 1. Primer pairs p1–p6 were used to characterize the 5^′^ and 3^′^ junctions of the *Th-EGFP* transgene insertion at the *Ugt8a* locus, whereas the genotyping primers were used to identify the *Ugt8a* exon 2-deleted allele.

**Table 1.**
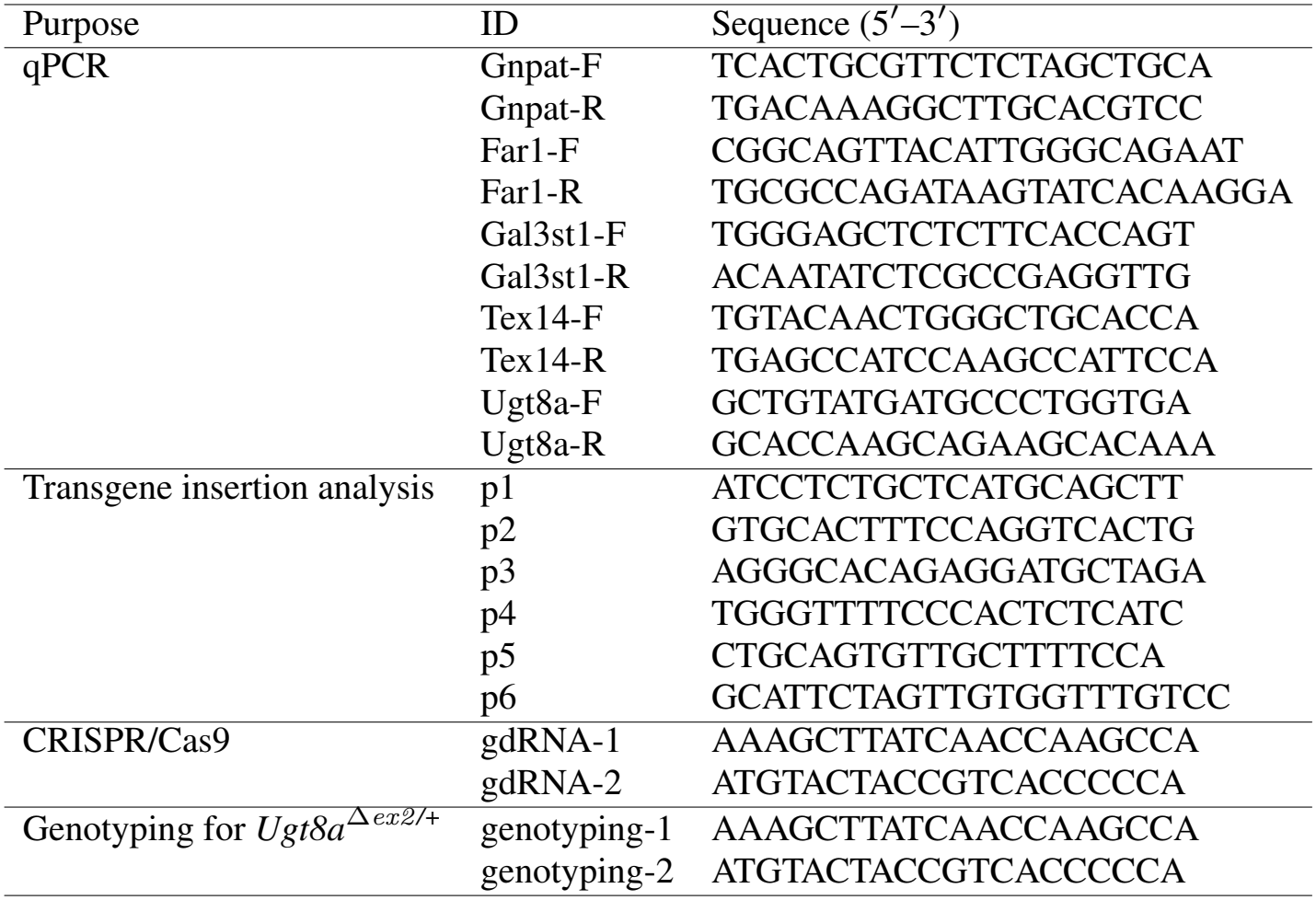
Oligonucleotide sequences used in this study.

**Table 2.** Antibodies and reagents used in this study.

| Name | Source/manufacturer | Catalog no. | Dilution |
|---|---|---|---|
| anti-Occludin | Gift from Prof. Mikio Furuse | – | 1:500 |
| anti-Claudin-11 | Gift from Prof. Mikio Furuse | – | 1:1000 |
| DI8 | Gift from Prof. Koich Honke | – | 1:16 |
| anti-TEX14 | Gift from Prof. Martin Matzuk | – | 1:1000 |
| anti-TEX14 | Proteintech (CL594-67982) | Mouse monoclonal (1A11D6), CoraLite 594-conjugated | 1:500 |
| Rhodamine-conjugated PNA | Vector Laboratories | RL-1072 | 1:1000 |
| Fluorescein-conjugated PNA | Vector Laboratories | FL-1071 | 1:1000 |
| Alexa FluorR 647-Streptavidin | Jackson Immuno Research | 016-600-084 | 1:1000 |
| Donkey anti-Mouse IgG (H+L), Alexa Fluor 647 | Invitrogen (A-31571) | Donkey polyclonal, highly cross-adsorbed | 1:1000 |
| Alexa Fluor 647-conjugated AffiniPure Donkey Anti-Rat IgG | Jackson Immuno Research | 712-605-153 | 1:1000 |
| Cy3-conjugated AffiniPure Donkey Anti-Rabbit IgG | Jackson Immuno Research | 711-165-152 | 1:1000 |

### Genome analysis

Genomic DNA was extracted from the skeletal muscle of *Ugt8a*^*Tg/Tg*^ mice using Genomic-tip 500/G (QIAGEN, Hilden, Germany). For PacBio continuous long-read (CLR) sequencing, a SMRTbell library was prepared using a SMRTbell Express Template Prep Kit 2.0 (Pacific Biosciences, Menlo Park, CA, USA) according to the manufacturer’s instructions. The library was size-selected using the BluePippin system (Sage Science, Beverly, MA, USA) with a lower cutoff of 30 kb. Sequencing was performed using the PacBio Sequel II system with one SMRT Cell 8M, Binding Kit 2.0, and Sequencing Kit 2.0. The sequencing run time was 20 h. For Illumina sequencing, genomic DNA was fragmented to an average size of 500 bp using the M220 Focused-ultrasonicator (Covaris Inc., Woburn, MA, USA). A paired-end library was constructed with a TruSeq DNA PCR-Free Library Prep kit (Illumina, San Diego, CA, USA), followed by size selection by an agarose gel electrophoresis and DNA recovery with a Zymoclean Large Fragment DNA Recovery Kit (Zymo Research, Irvine, CA, USA). The resulting library was sequenced on the Illumina NovaSeq 6000 system to generate 150 bp paired-end reads. PacBio CLR reads were assembled de novo using Canu v2.2 with the parameter genomeSize=3g. The resulting assembly was polished using Arrow implemented in SMRT Link v10.1 (Pacific Biosciences, Menlo Park, CA, USA). Illumina paired-end reads were then mapped to the polished assembly using BWA-MEM v0.7.17 with the -M option. Residual indels in the assembly were corrected using Pilon v1.23 with the --fix indels option. To estimate plasmid copy number, we generated a series of alternative genome assemblies by replacing the plasmid integration region with sequences containing 6–14 tandem copies of the plasmid. Illumina paired-end reads were mapped to each assembly using BWA-MEM v0.7.17 with the -M option, and per-base sequencing depth was calculated using the samtools depth command in SAMtools v1.9 with the -q 0 and -Q 0 options. For each assembly, the depth distribution across the repeat region was compared with the assembly-wide depth distribution, and the plasmid copy number was estimated based on the alternative assembly showing the closest agreement between the two distributions. The raw PacBio CLR and Illumina sequencing reads are being prepared for deposition in a public sequence repository. Accession numbers will be provided once assigned.

### Open field test

The open field test was performed to assess locomotor activity of *Ugt8a*^*+/+*^ and *Ugt8a*^*Tg/Tg*^ mice. Each mouse was placed individually in a square open-field arena (60 × 60 × 50 cm) with an open top, and behavior was recorded for 60 min. To minimize the influence of initial novelty and habituation, the first 15 min of recording was excluded from the analysis, and locomotor activity was quantified from the subsequent 15 min segment. Video recordings were analyzed using Fiji (version 2.16.0) (ImageJ, NIH, USA). The number of entries into the center area (inner 30 × 30 cm), the time spent in the center, the total distance traveled, the mean speed, and the maximum speed were calculated using R (version 4.5.1).

### Survival analysis

Kaplan–Meier survival curves were generated for *Ugt8a*^*+/+*^ and *Ugt8a*^*Tg/Tg*^ male mice using the survival package in R (version 4.5.1). The duration of survival was calculated in weeks from birth to death or up to 20 weeks. Differences in survival distribution between genotypes were assessed by the log-rank (Mantel–Cox) test.

### Histology and immunofluorescence staining

#### Immunofluorescence staining

Testes were fixed in 2 % paraformaldehyde (PFA) in PBS at 4 °C for 4 h, followed by overnight immersion in 30 % sucrose in PBS at 4 °C. Tissue samples were embedded in Tissue-Tek OCT compound (Sakura Finetek, Tokyo, Japan), rapidly frozen in liquid nitrogen, and stored at −80 °C until use. Frozen sections (8 µm) were washed with PBS, permeabilized with 0.1 % Triton X-100 in PBS, and blocked with 10 % donkey serum 0.1 % BSA 0.1 % tween20 in PBS for 1 h. The sections were then incubated with primary antibodies overnight and washed with PBS. After incubation with secondary antibodies for 1 h, the sections were washed again with PBS and mounted in 50 % glycerol in PBS containing 5 µg/mL Hoechst 33342 (Sigma-Aldrich, St. Louis, MO, USA). *Seminolipid staining*. Seminolipid staining was performed on frozen sections prepared as described above, without detergent treatment. Sections were blocked with 5 % skim milk in PBS for 1 h and incubated with DI8 (developed by K.Honke, Kochi University (Cheng et al., 2005)) for 30 min. After washing with PBS, sections were incubated with the secondary antibody for 1 h, washed again with PBS, and mounted in 50 % glycerol in PBS containing 0.1 % Hoechst33342. Fluorescence images were acquired using a Nikon AX confocal laser scanning system mounted on a Ti2 inverted microscope and equipped with a 40× water-immersion objective (Apo 40× WI λS DIC N2, NA 1.25; Nikon). *Hematoxylin and eosin staining*. Testes were fixed in Bouin’s solution (Sigma-Aldrich, St. Louis, MO, USA) at 4 °C overnight, transferred to 70 % ethanol, embedded in paraffin, sectioned at a thickness of 4 µm, and stained with hematoxylin and eosin. Bright-field images were acquired using an IX73 inverted microscope (Olympus, Tokyo, Japan) equipped with a LUCPlanFL N 40×/0.60 objective lens. The antibodies and reagents used in this study are listed in Supplementary Table 2.

### Quantitative RT–PCR

Total RNA was extracted using Sepasol-RNA I Super G (Nacalai Tesque, Kyoto, Japan) according to the manufacturer’s instructions. First-strand cDNA was synthesized from total RNA using ReverTra Ace with gDNA Remover (TOYOBO, Osaka, Japan). Quantitative RT–PCR was performed using SYBR Premix Ex Taq II on a CronoSTAR 96 Real-Time PCR System (Clontech, Shiga, Japan). The PCR cycling conditions were as follows: initial denaturation at 95 °C for 1 min, followed by 40 cycles of 95 °C for 15 s, 55 °C for 30 s, and 72 °C for 30 s. Melting-curve analysis was performed to confirm amplification specificity. Each reaction was run in duplicate. Ct values were obtained from the amplification curves, and absolute transcript levels were calculated using the standard-curve method. Standard cDNA templates for absolute quantification were generated from PCR products purified using the FastGene Gel/PCR Extraction Kit (Nippon Genetics, Tokyo, Japan).

### BTB tracer assay

Mice were anesthetized with sevoflurane, and the testes were surgically exposed. The tunica albuginea was punctured using a 29-gauge insulin needle, and Sulfo-NHS-LC-Biotin (7.5 mg mL^−1^; Funakoshi Co., Ltd., Tokyo, Japan) dissolved in phosphate-buffered saline (PBS) containing calcium and magnesium was injected using a Hamilton syringe. The injection volume was adjusted according to the testis size, up to a maximum of 25 µL per testis. Thirty minutes after injection, the mice were euthanized, and the testes were collected. Frozen sections were prepared as described above, and biotin was detected using fluorescently labeled streptavidin. The sections were co-stained for the BTB-associated proteins claudin-11 and occludin. Seminiferous tubules showing biotin penetration beyond the BTB into the adluminal compartment were classified as BTB-permeable tubules and quantified.

### Quantitative analysis of TEX14 structure

To quantitatively assess the structural alterations of TEX14-positive intercellular bridges, confocal Z-stack images were acquired using a Nikon AX confocal laser scanning system mounted on a Ti2 inverted microscope and equipped with a 60× oil-immersion objective (Plan Apo λD 60× Oil, NA 1.42; Nikon), with a Z-step size of 0.2 µm. Three-dimensional image analysis was performed using NIS-Elements Advanced Research software (version 6.10.02; Nikon Solutions, Tokyo, Japan) with the GA3 module. TEX14-positive signals were extracted by intensity thresholding and binarized to generate three-dimensional objects. Because TEX14 normally forms ring-shaped structures at intercellular bridges, the internal cavities of these objects were computationally filled to enable volumetric shape analysis. Morphological parameters, including sphericity, elongation, major axis length, minor axis length, and equivalent diameter, were calculated for each TEX14-positive object, as detailed in the Supplementary Information. Sphericity was used as the primary index of deviation from a spherical shape, while elongation and axis lengths were used to characterize changes in object geometry. The resulting quantitative data were exported and further analyzed using R software, with individual mice treated as independent biological replicates.

### Spermatogonial transplantation

Four-week-old C57BL/6 × DBA/2 F1 (BDF1) mice were treated with busulfan (44 mg/kg). At least one month after treatment, the animals were used as recipients for spermatogonial stem cell (SSC) transplantation. Donor cell suspensions were prepared from the testes of 5-10 dpp EGFP-expressing mice with either the *Ugt8a*^*+/+*^ or *Ugt8a*^*Tg/Tg*^ genotype. Single-cell suspensions were adjusted to a concentration of 1.0 × 10^8^ cells/mL, and 10 µL of the suspension was injected into the seminiferous tubules of recipient testes through the efferent duct. Each injection filled approximately 70 % of the seminiferous tubules (Brinster and Zimmermann, 1994). Recipient testes were collected three months after transplantation and used for subsequent analyses.

### Statistical analyses

Statistical analyses were performed using R version 4.5.1 (R Foundation for Statistical Computing, Vienna, Austria). The modality of TEX14 sphericity distributions was assessed using the ACR mode test implemented in the multimode package, with 1,000 bootstrap replicates. For TEX14 morphological analyses, individual structures were pooled across mice for distribution-based analyses, whereas mouse-level comparisons were performed using the mean values calculated for each mouse, treating mice as independent biological replicates. Detailed mouse-level measurements and statistical results are provided in Supplementary Tables S1 and S2.

## Ethics statement

All animal experiments were approved by the Institutional Animal Care and Use Committee of Shinshu University (Approval Nos. 021132, 021107, 022068, 023032, 023085, 024099, 024106, and 024090) and were conducted in accordance with the relevant guidelines and regulations for animal experimentation.

## Acknowledgements

We thank Dr. Masahito Ikawa for kindly providing green mice, Dr. Martin Matzuk for providing the anti-TEX14 antibody, Dr. Mikio Furuse for providing the anti-occludin and anti-claudin-11 antibodies, Seiya Nishikawa for reviewing the statistical analyses, and the members of S.T.’s laboratory for technical assistance and helpful discussions.

## Contribution

K.A., A.N., H.A., S.S., H.M., and A.T. acquired and assembled the data. K.A. analyzed the data. Y.M. analyzed the long-read sequencing data. T.I., T.Y., and K.H. provided essential materials and instructed experimental techniques. Y.F. generated the CRISPR-edited *Ugt8a* mice. K.A. and S.T. conceived the research, designed the experiments, interpreted the data, and wrote the manuscript. All authors reviewed and approved the final manuscript.

## Supplementary

Supplementary information is provided in the accompanying supplementary document.

