## Supplementary information and videos for "Seminolipids in germ cells contribute to intercellular bridge organization and blood–testis barrier integrity": 20261130_supplementary_ver5.3.pdf


### Quantification of three-dimensional intercellular bridge morphology

Three-dimensional morphological parameters of TEX14-positive intercellular bridges were quantified using NIS-Elements AR (version 6.10.02, Nikon). Equivalent diameter (*EqDiameter*) was defined as the diameter of a sphere having the same volume as the measured object and was calculated as

$$\text{EqDiameter} = \left(\frac{6V}{\pi}\right)^{1/3}, \tag{1}$$

where $V$ represents the object volume.

The major, minor, and second minor axis lengths were determined from three orthonormal axes obtained by principal component analysis (PCA) of binary voxels. Elongation was calculated as

$$\text{Elongation} = \frac{\text{Major}}{(\text{Minor1} + \text{Minor2})/2}. \tag{2}$$

Sphericity was calculated as

$$\text{Sphericity} = \frac{\sqrt[3]{\pi(6V)^2}}{S}, \tag{3}$$

where $S$ represents the object surface area. A sphericity value of 1 corresponds to a perfect sphere, with lower values indicating increasing deviation from a spherical shape.

**Table S1.** Mouse-level quantitative analysis of TEX14 morphology.

| Genotype | Replicate | Structures ($n$) | Sphericity | Elongation | Major axis ($\mu$m) | Minor axis ($\mu$m) | Equivalent diameter ($\mu$m) |
|---|---|---|---|---|---|---|---|
| $Ugt8a^{+/+}$ | 1 | 278 | $0.839 \pm 0.090$ | $1.925 \pm 0.457$ | $3.196 \pm 1.132$ | $1.987 \pm 0.521$ | $2.160 \pm 0.514$ |
| $Ugt8a^{+/+}$ | 2 | 122 | $0.868 \pm 0.061$ | $1.893 \pm 0.458$ | $3.304 \pm 0.965$ | $2.071 \pm 0.450$ | $2.332 \pm 0.527$ |
| $Ugt8a^{+/+}$ | 3 | 216 | $0.852 \pm 0.072$ | $1.928 \pm 0.482$ | $3.696 \pm 1.276$ | $2.299 \pm 0.600$ | $2.519 \pm 0.561$ |
| $Ugt8a^{\text{Tg/Tg}}$ | 1 | 138 | $0.777 \pm 0.087$ | $2.418 \pm 0.758$ | $3.910 \pm 1.910$ | $2.011 \pm 0.760$ | $2.192 \pm 0.646$ |
| $Ugt8a^{\text{Tg/Tg}}$ | 2 | 116 | $0.777 \pm 0.106$ | $2.380 \pm 0.827$ | $4.375 \pm 2.172$ | $2.300 \pm 1.046$ | $2.427 \pm 0.732$ |
| $Ugt8a^{\text{Tg/Tg}}$ | 3 | 85 | $0.765 \pm 0.105$ | $2.545 \pm 0.872$ | $4.450 \pm 2.235$ | $2.262 \pm 1.184$ | $2.351 \pm 0.839$ |

Each replicate represents one mouse. Values are presented as mean $\pm$ SD of individual TEX14-positive structures analyzed within each mouse. Early-stage spermatocytes were analyzed in $Ugt8a^{+/+}$ mice, whereas multinucleated giant cell (MGC)-associated TEX14-positive structures were analyzed in $Ugt8a^{\text{Tg/Tg}}$ mice.

**Table S2.** Mouse-level statistical comparison of TEX14 morphology.

| Parameter | $Ugt8a^{+/+}$ (mean ± SD) | $Ugt8a^{Tg/Tg}$ MGC (mean ± SD) | *P* value |
|---|---|---|---|
| Sphericity | 0.853 ± 0.015 | 0.773 ± 0.007 | 0.0042 |
| Elongation | 1.915 ± 0.019 | 2.447 ± 0.086 | 0.0065 |
| Major axis length ($\mu$m) | 3.399 ± 0.263 | 4.245 ± 0.292 | 0.0207 |
| Minor axis length ($\mu$m) | 2.119 ± 0.161 | 2.191 ± 0.157 | 0.6078 |
| EqDiameter ($\mu$m) | 2.337 ± 0.179 | 2.324 ± 0.120 | 0.9223 |

Values are presented as mean ± SD of three biological replicates ($n = 3$ mice per group). Statistical comparisons were performed using Welch's two-sample *t*-test, with each mouse treated as an independent biological replicate.

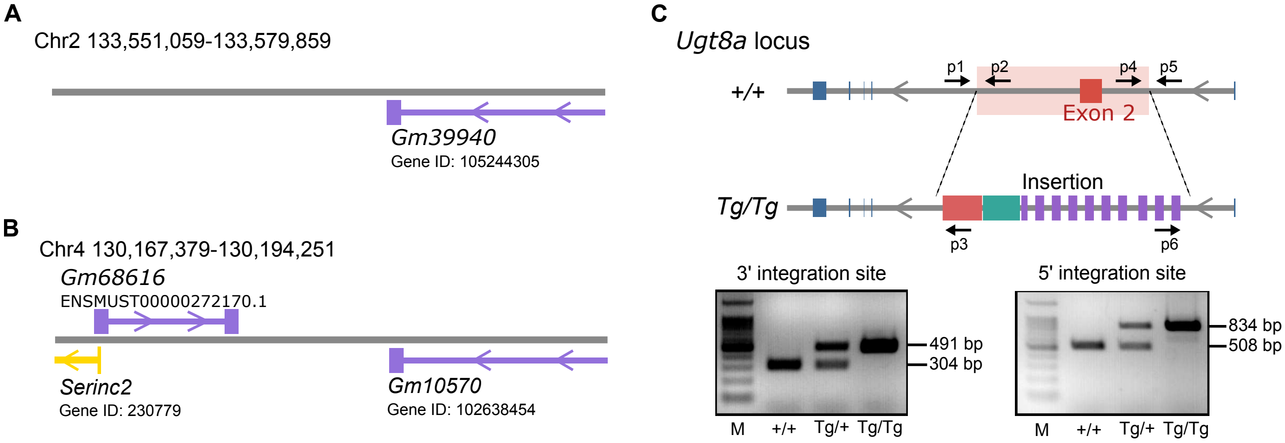


**Figure S1.** (A) Schematic representation of transgene-associated sequences derived from chromosome 2. (B) Schematic representation of transgene-associated sequences derived from chromosome 4. (C) Genomic PCR confirming both the $5'$and $3'$integration sites using the specific primer sets.

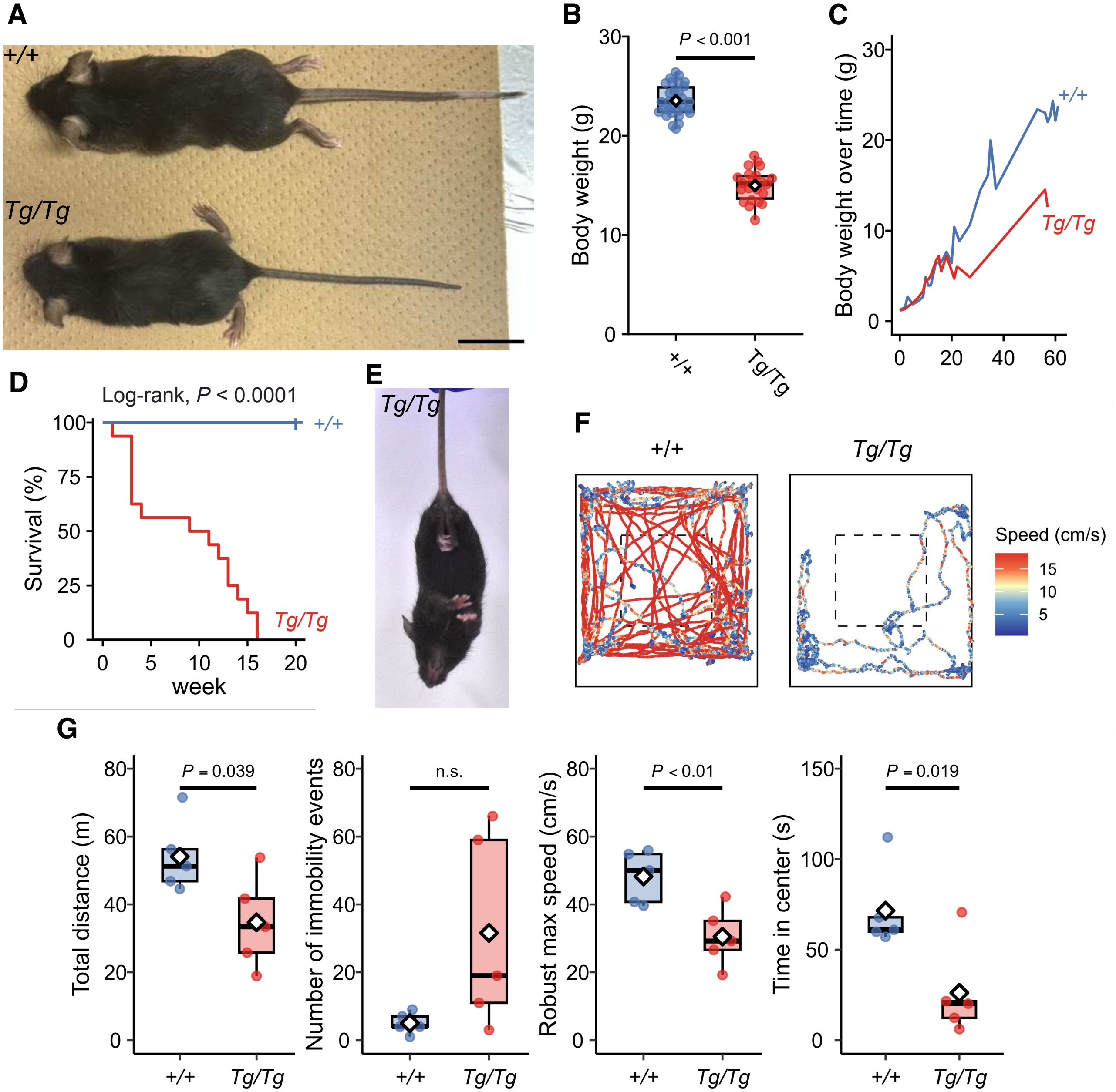


**Figure S2.** Growth and behavioral phenotypes of $Ugt8a^{\mathrm{Tg/Tg}}$ mice. (A) Gross appearance of adult $Ugt8a^{+/+}$ and $Ugt8a^{\mathrm{Tg/Tg}}$ mice. (B) Body weight of $Ugt8a^{+/+}$ ($n = 30$), $Ugt8a^{\mathrm{Tg/Tg}}$ ($n = 22$). (C) Postnatal body weight changes in $Ugt8a^{+/+}$ and $Ugt8a^{\mathrm{Tg/Tg}}$ mice from birth to 56 d. Lines represent mean body weight. (D) Kaplan–Meier survival curves of $Ugt8a^{+/+}$ ($n = 6$) and $Ugt8a^{\mathrm{Tg/Tg}}$ ($n = 16$) mice monitored for 20 weeks. Statistical significance was assessed using the log-rank test. (E) Representative images of hindlimb clasping behavior observed in $Ugt8a^{\mathrm{Tg/Tg}}$ mice during tail suspension. (F) Representative trajectories of spontaneous locomotor activity during the open-field test. The dashed square indicates the central area defined for quantitative analysis. (G) Quantification of robust maximum speed (defined as the 99.9th percentile of instantaneous speed), time spent in the central area, total distance traveled, and the number of immobility events during the open-field test in $Ugt8a^{+/+}$ ($n = 5$) and $Ugt8a^{\mathrm{Tg/Tg}}$ ($n = 5$) mice. Immobility events were defined as periods of $\geq 5\,\mathrm{s}$ with speed $< 1\,\mathrm{cm\,s^{-1}}$.Statistical significance was assessed using Welch’s two-tailed *t*-test unless otherwise indicated. Scale bars: (A), 2 cm.

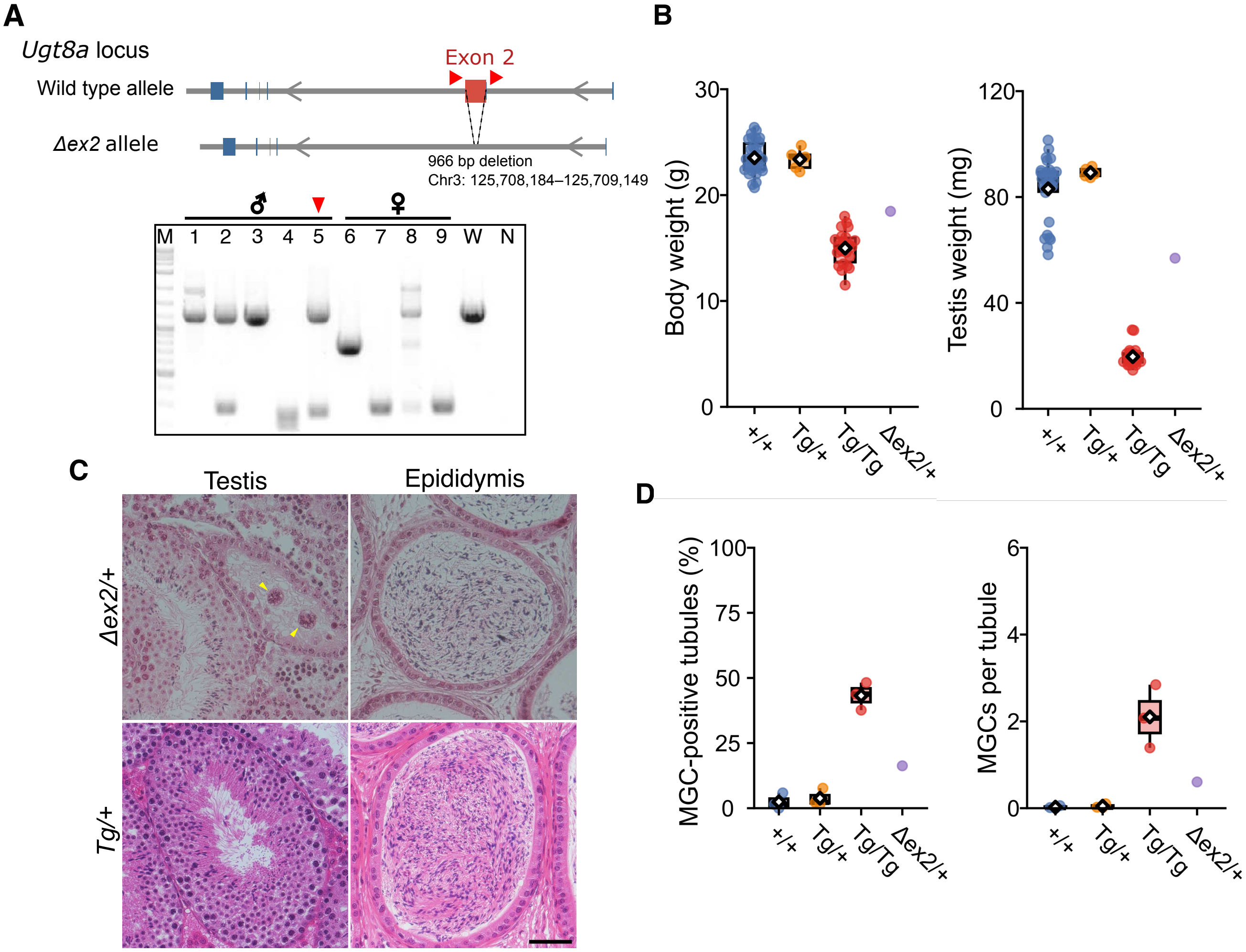


**Figure S3.** Characterization of CRISPR-generated *Ugt8a* exon 2-deleted mouse. (A) Genotyping PCR of CRISPR-generated mice carrying an exon 2 deletion in *Ugt8a*. Mice #2 and #5 were positive for the targeted deletion; however, only mouse #5 survived and was used for subsequent analysis. The red arrowhead indicates mouse #5. W, wild-type control; N, negative control. (B) Body weight (left) and left testis weight (right) of $Ugt8a^{+/+}$ ($n = 30$), $Ugt8a^{\text{Tg}/+}$ ($n = 5$), $Ugt8a^{\text{Tg/Tg}}$ ($n = 22$), and $Ugt8a^{\Delta ex2/+}$ ($n = 1$) mice. For the $Ugt8a^{+/+}$ and $Ugt8a^{\text{Tg/Tg}}$ groups, body weight data from Fig. S2B and left testis weight data from Fig. 2B are shown again for comparison. (C) Representative H&E-stained testis section from the $Ugt8a^{\Delta ex2/+}$. Yellow arrowheads indicate MGCs. Scale bar, 50 µm. (D) Percentage of seminiferous tubules containing MGCs and number of MGCs per seminiferous tubule in $Ugt8a^{+/+}$ ($n = 3$), $Ugt8a^{\text{Tg}/+}$ ($n = 3$), $Ugt8a^{\text{Tg/Tg}}$ ($n = 3$), and $Ugt8a^{\Delta ex2/+}$ ($n = 1$) mice. Data for the $Ugt8a^{+/+}$ and $Ugt8a^{\text{Tg/Tg}}$ groups are shown again from Fig. 2D for comparison.

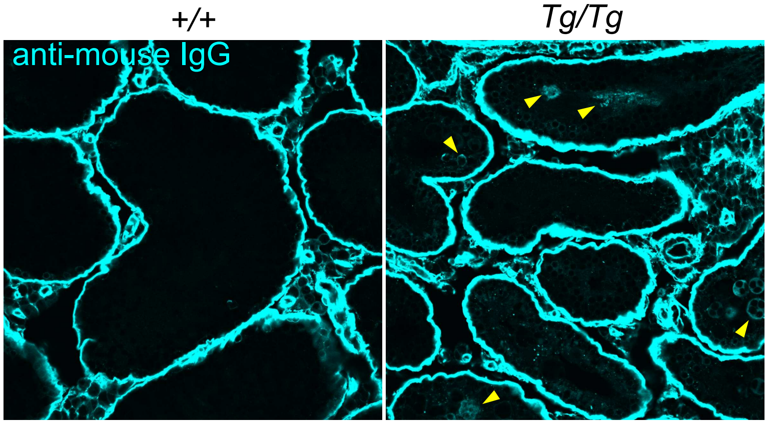


**Figure S4.** Secondary antibody-derived signals in *Ugt8a*$^{Tg/Tg}$ testes. Representative images of no-primary-antibody controls for DI8 immunofluorescence staining in *Ugt8a*$^{+/+}$ and *Ugt8a*$^{Tg/Tg}$ testes. Signals detected by the anti-mouse secondary antibody were observed in the luminal regions of *Ugt8a*$^{Tg/Tg}$, but not *Ugt8a*$^{+/+}$, seminiferous tubules. Yellow arrowheads indicate secondary antibody-derived signals.
